# The unusual role of adaptor protein Epsin in *Leishmania* virulence factor localization

**DOI:** 10.64898/2026.12.15.774250

**Authors:** Roman Telittchenko, Albert Descoteaux

**Affiliations:** Institut national de la recherche scientifique, Centre Armand-Frappier Santé Biotechnologie, Laval, QC, Canada

**Keywords:** Epsin, *Leishmania*, Host-pathogen interactions, virulence factor, macrophage, Lipophosphoglycan

## Abstract

Upon transmission to the mammalian host, *Leishmania* is phagocytosed by macrophages where it creates parasitophorous vacuoles. Inside, parasites rely on endocytic mechanisms to acquire essential nutrients from the host cell; however, this aspect remains poorly understood and uncharacterized. To deepen our understanding of the *Leishmania* endocytic pathway and its importance for the parasite’s health, we studied Epsin; an adaptor protein of the clathrin-mediated endocytic pathway. Using a *L. mexicana* Cas9-T7RNAP engineered strain, we endogenously introduce a fluorescently tagged Epsin to monitor the localization of this protein during infection in murine bone marrow derived macrophages (BMM) and report that Epsin remained within the parasite and did not detectably relocate within the macrophage. We also generated *EPSIN*-null parasites by homologous recombination and demonstrated that these parasites presented growth defects in axenic culture and reduced burden and growth within infected macrophages. We also observed that the surface virulence glycolipid lipophosphoglycan (LPG) localization is affected on the parasite surface and its release within infected macrophages in the initial hour of infection by Epsin deletion. This research aims to enrich our understanding of parasite biology, further deepening our knowledge on the complex host-pathogen interactions.

## Introduction

The protozoan parasite *Leishmania* is the causative agent of a spectrum of diseases which range from deadly visceral pathologies, to destructive mucocutaneous lesions and to localized self-healing cutaneous infections collectively known as leishmaniasis. The parasite leads a dimorphic life-cycle, consisting of two different hosts: the sand fly vector and mammalian organisms. The parasite is inoculated into the host’s body by an infected sand fly and subsequently taken up by host phagocytic cells (1,2). During infection, the parasites employ virulence factors to hijack the host cell’s phagosomal compartment and convert it to a specialized niche termed the parasitophorous vacuole (PV) within which they replicate (1,3–8). Besides providing a safe replicatory niche, the PV also interacts with various trafficking vesicles and subcellular compartments of the host cell to acquire essential nutrients that are indispensable for the growth of this auxotrophic organism (2,9–12). Although there exists a good amount of literature describing how the parasite can hijack the host cell and evade the immune system, little is known about the mechanisms involved in how nutrients are targeted to the PV, how they enter it and how they are acquired by the parasite.

Endocytosis is a mechanism by which the cell acquires various material from the surface, internalizes and sorts it within various cellular compartments. It encompasses several different mechanisms, including the well described Clathrin-mediated endocytic pathway (CME) that is present in all eukaryotic cells, required for various biological processes (13,14). To fulfill these functions and to traffic the cargo to the correct destination, various accessory/adaptor proteins involved in this pathway are required to interact with this specific cargo (14–19). One such adaptor that is implicated in CME is EPS15 interacting protein (Epsin), which is found in different forms within mammalian cells. These include Epsin-1 and −2 distributed ubiquitously among cells and enriched in brain tissue (20,21), Epsin-3 primarily expressed in keratinocytes (22–24) and the last one is the Epsin-like analog ubiquitously expressed in all cells, Epsin-related protein (EpsinR), involved in vesicle transfer between the trans-Golgi network and endosomes (23,25,26). These proteins fulfill vital functions in endocytosis which involve membrane curvature of forming vesicles (27), ubiquitinated cargo selection (16,17) and interaction with other endocytic molecular players such as clathrin and AP-2 (20,23,28).

Although higher eukaryotic organisms express 4 Epsin paralogs, fungi, such as *Saccharomyces cerevisiae* and *Candida albicans*, have 2 Epsin paralogs (29,30) and other less complex eukaryotic organisms, such as *Typanosoma brucei*, *Giardia lamblia* and other unicellular parasites, contain 1 form of Epsin (31–33) and it is known to be involved in the endocytic mechanisms of these organisms. In general, Epsin deletion in these pathogens leads to developmental failure, loss of virulence, reduced fitness and defective endocytosis (30–32,34–36), whereas in mammalian organisms, it results in a lethal outcome (37) or it impairs development and cell division which could cause lethality (38–41). However, Epsin’s implication in *Leishmania* biology and in host-parasite relation is currently undescribed. Therefore, our study is the first to describe the role of this protein in parasite virulence and development within an infected host cell. We report here that Epsin deletion reduces parasite growth both in axenic culture and in infected host cells and it disrupts the localization of virulence factors on the parasite’s surface.

## Results

### Comparative genomics of Epsin adaptor proteins

No prior studies have previously described the Epsin homologue in *Leishmania*. Therefore, sequences of *Homo sapiens* Epsin-1 and Epsin-R, the previously described Epsin of *Trypanosoma brucei* (31) and *L. major* were obtained for comparison with *L. mexicana* Epsin sequence. Only one type of Epsin has been identified in various *Leishmania* species in the consulted databases. Protein sequences for Epsin of the aforementioned organisms were first compared through the basic local alignment search tool (BLASTp) and Uniprot align tool for sequence homology. We found that LmexEpsin displayed significant sequence homology with those of other species only in the region of the first 180 residues (Fig 1A). The given region contains the ENTH domain of Epsin which was found to be at 39% specific similarity between *L. mexicana* and *Trypanosoma,* with a 54% sequence similarity overall. Compared to human proteins, LmexEpsin was 34% identical with both human Epsin-1 and Epsin-R strictly in the region of the ENTH domain (Fig 1A). When LmexEpsin was compared to that of *L. major*, the sequence was found to be 86% identical overall and their ENTH were highly conserved at 94% homology found at the same molecular position. Several conserved residues across all species were observed in the ENTH domains (Fig 1A). Structurally, *Leishamania* Epsin does not express any known domains or binding motifs described for any of the human Epsin proteins. No ubiquitin-interacting motif, NPF domain, AP/GGA-binding motif or any other structure has been identified aside the ENTH domain (Fig 1B). The lack of AP/GGA-binding motif suggests that *Lesihmania* Epsin does not localize to the Golgi, suggesting that its role may differ from the one described for human EpsinR. Interestingly, through the Eukaryotic Linear Motif (ELM) Resource, we were able to identify that *Leishmania* Epsin contains a potential binding site for both clathrin and AP-2 (LLVID and DPF or DPW depending on the respective specie).

**Figure 1:**
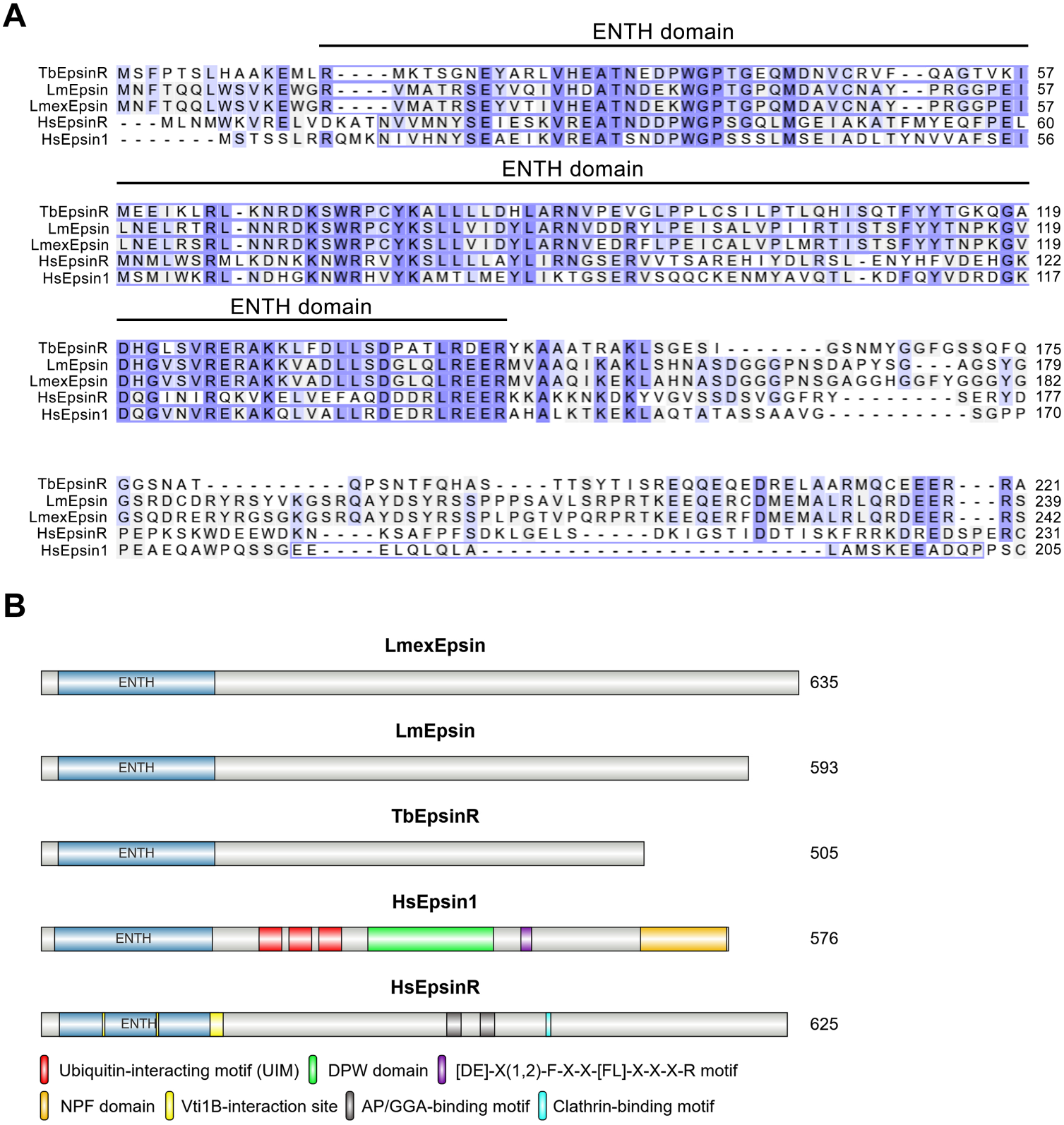
Comparison of ENTH-domain sequences and protein structure. **(A)** Sequence comparison of ENTH domains of Epsin between *L. mexicana* and Epsin proteins of *L. major* or *T. brucei* or Epsin-1 and Epsin-R of *H. sapiens* origin. The sequence alignments were performed and generated by the uniport alignment tool. Sequence depicts the first residues from position 1 to 250 containing the ENTH domain where most sequence homology was observed with the rest of the sequence having little or no homology with other species. Residues on a dark blue background are strictly conserved, residues on a light blue background are conserved in 75% of included sequences. Boxed residues represent the ENTH domain of each Epsin, which is also identified above the aligned sequences. **(B)** Ribbon representations of *L. mexicana* Epsin (LmexEpsin), *L. major* Epsin (LmEpsin), *T. brucei* EpsinR (TbEpsinR), *H. sapiens* Epsin-1 (HsEpsin-1) and *H. sapiens* Epsin-R (HsEpsin-R). The ENTH domain is represented by the light blue box and the other known binding motifs and domains are represented by other colored boxes. The overall length of the predicted polypeptides is shown on the right.

### Generation of *L. mexicana EPSIN*-null mutant

To investigate the role of LmexEpsin, we generated an *EPSIN-*null (Δ*Epsin*) mutant by double targeted gene replacement. To this end, wild type (WT) *L. mexicana* M379 promastigotes underwent two successive rounds of transfection and drug selection using the *EPSIN* targeting constructs depicted in Fig 2A. After obtaining the resulting hygromycin B- and blasticidin S-resistant Δ*Epsin* parasites, they were subsequently transfected with an *Epsin* containing expression vector to generate add-back *EPSIN-*expressing parasites (Δ*Epsin*+*EPSIN*). PCR analysis of genomic DNA confirmed the replacement of both endogenous *EPSIN* alleles, whereas RT-PCR analysis of total RNA demonstrated the absence of detectable *EPSIN* transcripts in Δ*Epsin* parasites and their presence in the complemented line (Fig 2B). Taken together, this data indicates that we have generated a viable *L. mexicana* Δ*Epsin* mutant and its isogenic complemented counterpart.

**Figure 2:**
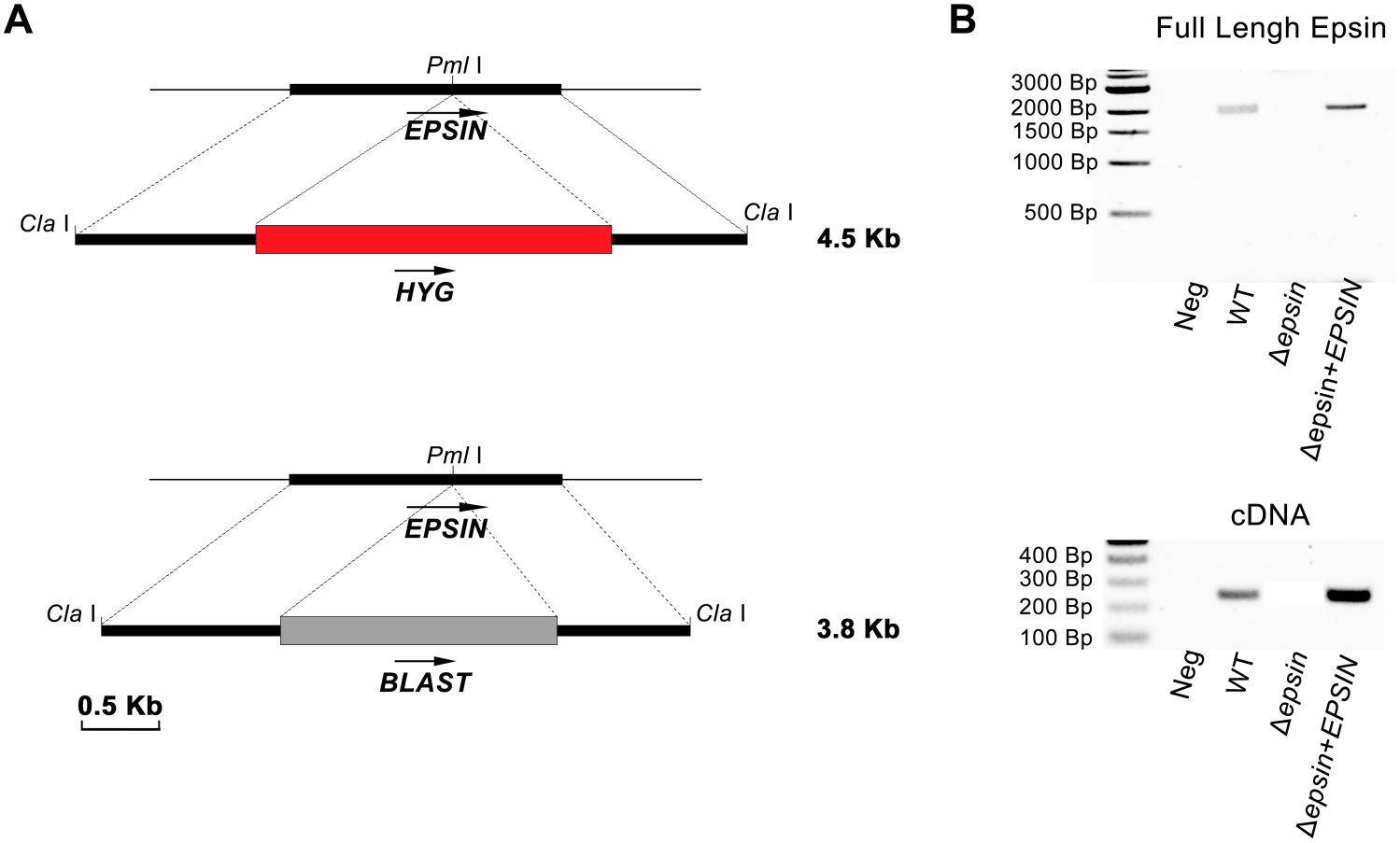
Targeted deletion and complementation of the *EPSIN* gene in *Leishmania mexicana*. **(A)** Representation of *Epsin::*Δ*HYG* and *Epsin::*Δ*BLAST* targeting constructs for the disruption of the *EPSIN* gene. For both constructs, the *HYG* and *BLAST* resistance cassettes (Red and grey box respectively) were inserted into the *PmlI* restriction site within the *EPSIN* ORF (Black rectangle). Each cassette was inserted sequentially to ensure that both alleles of the gene were disrupted. The dashed lines delimit the regions of recombination between the target gene and targeting constructs. The arrows indicate gene orientation. **(B)** Genomic DNA and RNA from different *Leishmania* lines was amplified by PCR with specific oligonucleotides to determine the presence of wildtype *EPSIN* gene. The PCR product size for the full genomic DNA and cDNA are 1908bp and 250 bp respectively. No DNA containing sample was loaded as a negative control (Neg) for each PCR.

### Loss of *EPSIN* impacts promastigote growth and parasite burden in infected macrophages

We next investigated the impact of *EPSIN* deletion on parasite growth in axenic cultures and during macrophage infection. In axenic cultures, Δ*Epsin* promastigote displayed a slower growth rate than WT promastigotes (Fig 3A). This defect was not rescued in the complemented Δ*Epsin*+*EPSIN* line, indicating that episomal *EPSIN* expression was insufficient to restore WT axenic growth. Then, we infected bone marrow-derived macrophages (BMM) with metacyclic promastigotes from each line and monitored parasite burden over 72h. At 2h post-infection, the parasite burden was 50% lower in BMM infected with Δ*Epsin* parasites and 25% lower in BMM infected with Δ*Epsin*+*EPSIN* parasites than in BMM infected with WT parasites (Fig. 3B). Over the subsequent 72h time course, the parasite burden increased by 60% in WT-infected BMM, whereas it remained unchanged relative to the 2 h time point in BMM infected with either Δ*Epsin* or Δ*Epsin*+*EPSIN* parasites. However, the parasite burden remained significantly higher in BMM infected with the Δ*Epsin*+*EPSIN* parasites compared to the BMM infected with the Δ*Epsin* parasites over the 72h time course (Fig 3B). Together, these results indicate that *EPSIN* contributes to optimal promastigote growth in axenic culture and to the establishment and growth of *L. mexicana* in macrophages. Although episomal *EPSIN* expression partially improved the early parasite burden, it did not restore the subsequent increase in parasite burden or WT growth in axenic culture.

**Figure 3:**
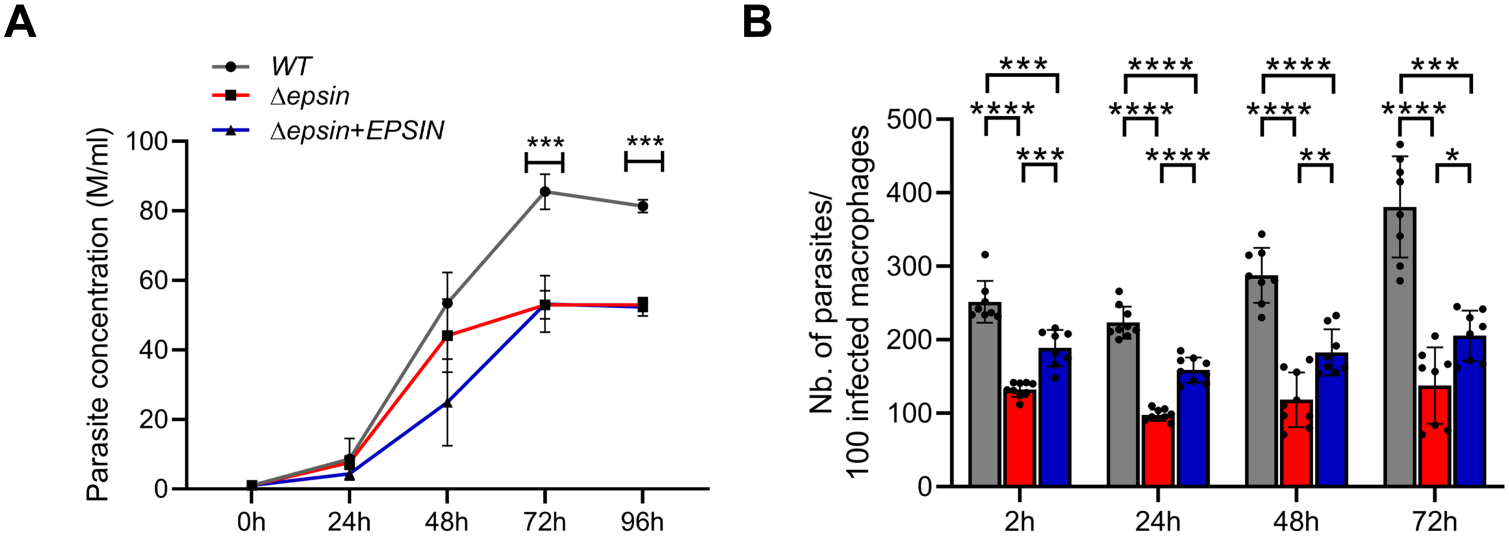
Epsin is necessary for *L. mexicana* replication. **(A)** Axenic growth curve of late log-phase WT, Δ*Epsin* and Δ*Epsin*+*EPSIN* promastigotes. All parasite lines were cultured at initial concentration of 1×10^6^/ml for 2, 24, 48, 72 and 96h. The data are presented as mean values from three independent experiments. ***, P< 0.001 in respect to WT control group according to two-way ANOVA multiple-comparison test. **(B)** BMM were infected with metacyclic WT, Δ*Epsin* and Δ*Epsin*+*EPSIN* promastigotes and parasite burden was quantified at 2, 24, 48 and 72h post-infection. The data are presented as mean values ± SD from three independent experiments done in triplicates. ****, P< 0.0001; ***, P< 0.001; **, P< 0.01; *, P< 0.05 according to two-way ANOVA multiple-comparison test.

### LmexEpsin localizes predominantly to the flagellar pocket area of the parasite and is not detectably released in macrophages

To further investigate the role of LmexEpsin, we employed the CRISPR/Cas9 genome editing system (42) to endogenously tag Epsin at its C-terminus with mNeonGreen-3XMyc (Neon-Epsin). Expression of LmexEpsin mNeonGreen-3XMyc fusion protein was confirmed by western blot analysis of whole promastigote lysates (Fig 4A). Confocal immunofluorescence microscopy revealed that LmexEpsin mNeonGreen-3XMyc concentrates predominantly at the anterior region of the promastigotes, between the kinetoplast and flagellum, consistent with its localization at the flagellar pocket region (Fig 4B). A weaker signal was also detected throughout the promastigote cytoplasm. Then, we examined LmexEpsin mNeonGreen-3XMyc expression and localization in infected BMM at various timepoints post-infection. Up to 96h post-infection, LmexEpsin mNeonGreen-3XMyc was expressed in amastigotes, where its signal remained concentrated near the kinetoplast (Fig 4C, supplementary video 1-6). Interestingly, we also observed that at 2h post-phagocytosis the fluorescent signal seems to decrease compared to other timepoints (Fig 4C, Supplementary videos 1-6). Concisely, we did not detect LmexEpsin-mNeonGreen-3XMyc outside the parasites, indicating that the fusion protein was not detectably released into the host cell under the conditions examined.

**Figure 4:**
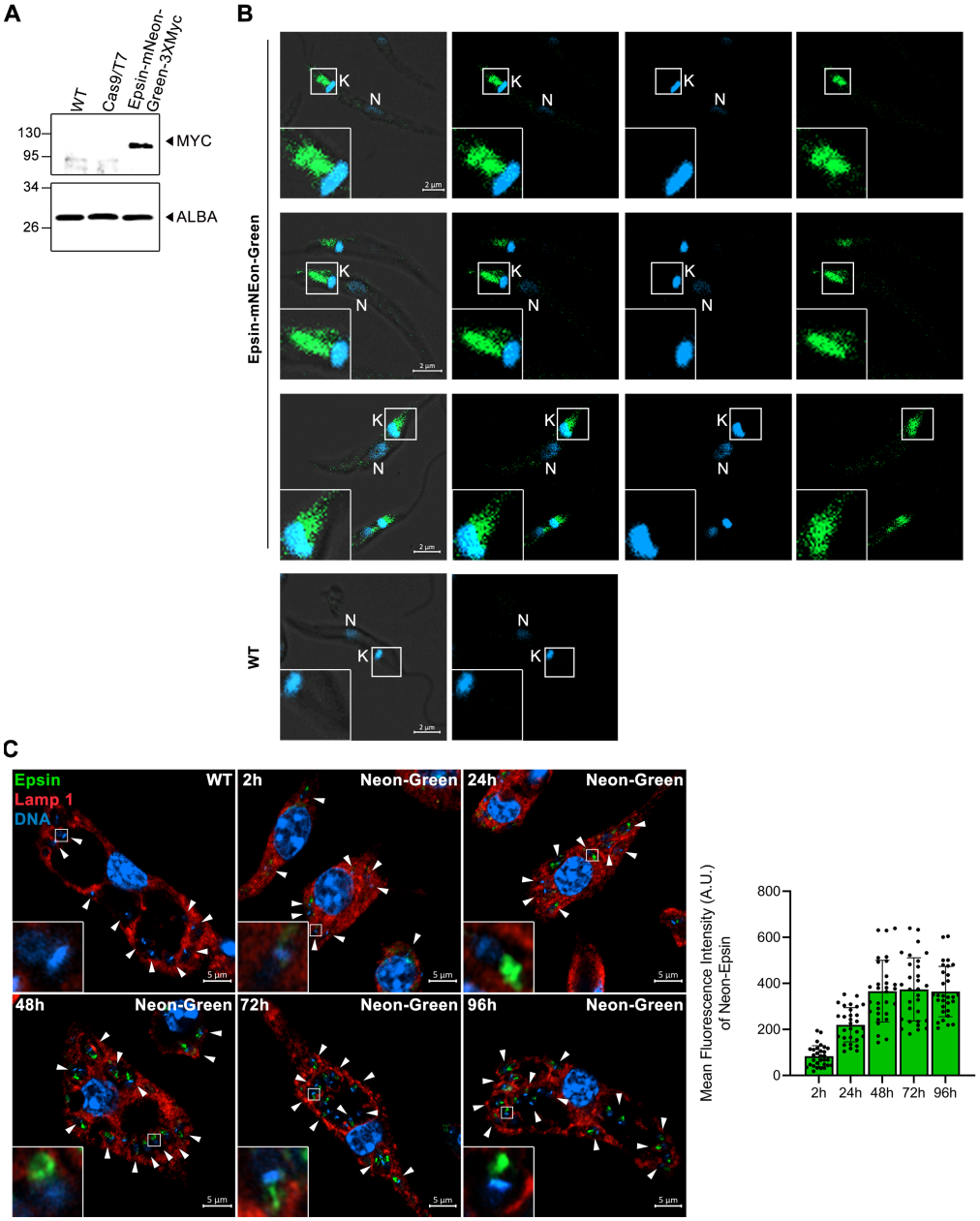
Epsin localizes to the flagellar pocket and is not detectably released into the host cell. **(A)** Presence of mNeon-Green-3XMyc was assessed by western blot analysis from total lysates obtained from WT and LmexEpsin mNeon-Green-3XMyc parasites. *L. mexicana* Cas9/T7 parasites were used as a control and Alba was used as a loading control. Immunoblots shown are representative of three independent experiments. **(B)** *L. mexicana* LmexEpsin mNeon-Green parasites were generated by CRISPR/Cas9 system and Epsin localization (green) was assessed by confocal immunofluorescence microscopy. *L. mexicana* WT parasites were used as a control. DNA is in blue. Insets display Epsin localization within parasites. Scale bar, 2µm. K, Kinetoplast; N, Nucleus. **(C)** BMM were infected with *L. mexicana* LmexEpsin mNeon-Green-3XMyc parasites and the presence and location of *Leishmania* Epsin was assessed by confocal immunofluorescence microscopy at 2, 24, 48, 72 and 96h post-infection. *L. mexicana* WT parasites were used as control. DNA is in blue, LAMP-1 staining is red. White arrows denote internalized parasites. Representative images from 3 experiments are shown. Insets display Epsin localization within parasites. Scale bar, 5µm. Graph represents comparison of mean fluorescence intensity of Epsin mNeon-Green at different timepoints. The data are presented as mean values ± SD from three independent experiments (n=30 parasites per timepoint).

### *EPSIN* deletion impairs surface localization of the virulence glycoconjugate lipophosphoglycan

In *Trypanosoma brucei*, deletion of *EPSIN* impairs the endocytosis of glycosylphosphatidylinositol (GPI)-anchored variant surface antigen (VSG) and other surface molecules, affecting the parasite’s viability within its host (31,35). These findings led us to investigate whether LmexEpsin contributes to the surface localization of *Leishmania*’s major glycoconjugate of the promastigote surface coat, lipophosphoglycan (LPG) (43). Confocal immunofluorescence microscopy observations on fixed, non-permeabilized WT *L. mexicana* promastigotes showed the LPG staining over the entire parasite surface membrane (Fig 5A). Strikingly, surface staining of LPG was markedly reduced in Δ*Epsin* promastigotes, whereas episomal expression of *EPSIN* in Δ*Epsin* parasites restored the WT phenotype (Fig 5A). In contrast, LPG staining was similar in WT, Δ*Epsin* and Δ*Epsin+EPSIN L. mexicana* promastigotes following fixation and permeabilization (Fig 5A). Consistently, western blot analysis of whole promastigote lysates revealed comparable levels of total LPG in all three parasite lines (Fig 5B). Together, these results indicate that *EPSIN* deletion impairs surface localization of LPG without significantly affecting total LPG abundance. To determine whether this phenotype extended to another secreted glycoconjugate, we assessed the release of phosphoglycan-containing secreted acid phosphatase (sAP) into promastigote culture supernatants. sAP release was unaffected by *EPSIN* deletion (Fig 5C). Confocal fluorescence microscopy further revealed the colocalization of both LPG and LmexEpsin mNeonGreen-3XMyc in the flagellar pocket region (Fig 5D), suggesting that LmexEpsin may contribute to LPG surface localization. We next investigated whether *EPSIN* deletion affected the amount of LPG in macrophages following parasite uptake, given that previous evidence indicates that LPG can be transferred to host-cell compartments (44). At 30min post-infection, the intensity of LPG staining was significantly lower in macrophages infected with Δ*Epsin* parasites than in those infected with WT and Δ*Epsin*+*EPSIN* (Fig 6). However, this difference was no longer detectable at later time points, when LPG staining intensity was comparable among macrophages infected with WT, Δ*Epsin*, or Δ*Epsin*+*EPSIN* parasites.

**Figure 5:**
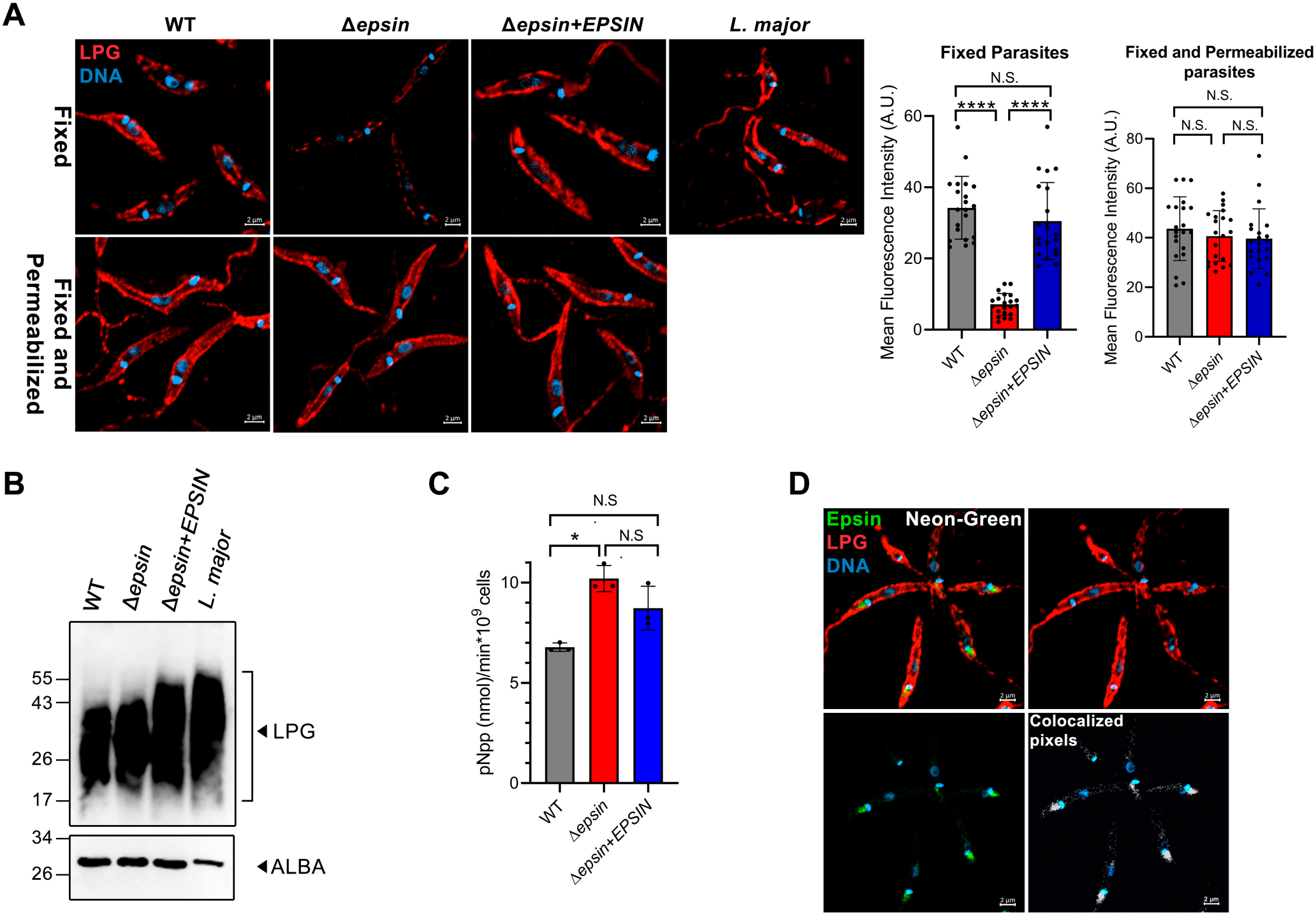
LPG distribution on the cell surface is negatively affected in Δ*Epsin* parasites. **(A)** Distribution of LPG (red) in WT, Δ*Epsin* and Δ*Epsin*+*EPSIN* promastigotes assessed by confocal immunofluorescence microscopy. Top panel depicts parasites that were fixed and stained, bottom panel depicts parasites that were fixed, permeabilized and stained. *L. major* parasites were used as staining control. DNA is in blue. Representative images from 3 experiments are shown. Scale bar, 2µm. Graphs represent comparison of mean fluorescence intensity between WT, Δ*Epsin* and Δ*Epsin*+*EPSIN* for fixed and fixed and permeabilized cells respectively. The data are presented as mean values ± SD from three independent experiments (n=30 parasites per condition). ****, P< 0.0001 according to two-way ANOVA multiple-comparison test. **(B)** Levels of LPG were assessed by western blot analysis from total lysates obtained from WT, Δ*Epsin* and Δ*Epsin*+*EPSIN*. *L. major* parasites were used as an LPG level control and Alba was used as a loading control. Immunoblots shown are representative of three independent experiments. **(C)** Total secreted acid phosphatase activity was assessed by colorimetric detection assay from samples obtained from supernatants of WT, Δ*Epsin* and Δ*Epsin*+*EPSIN* promastigote cultures. *, P< 0.05 according to one-way ANOVA. Graph is representative of 3 independent experiments done in triplicate **(D)** Colocalization (white pixels) of LmexEpsin mNeon-Green-3XMyc (green) with LPG (red) was assessed by confocal immunofluorescence microscopy in promastigotes. DNA is in blue. Representative images from 3 experiments are shown. Scale bar, 2µm.

**Figure 6:**
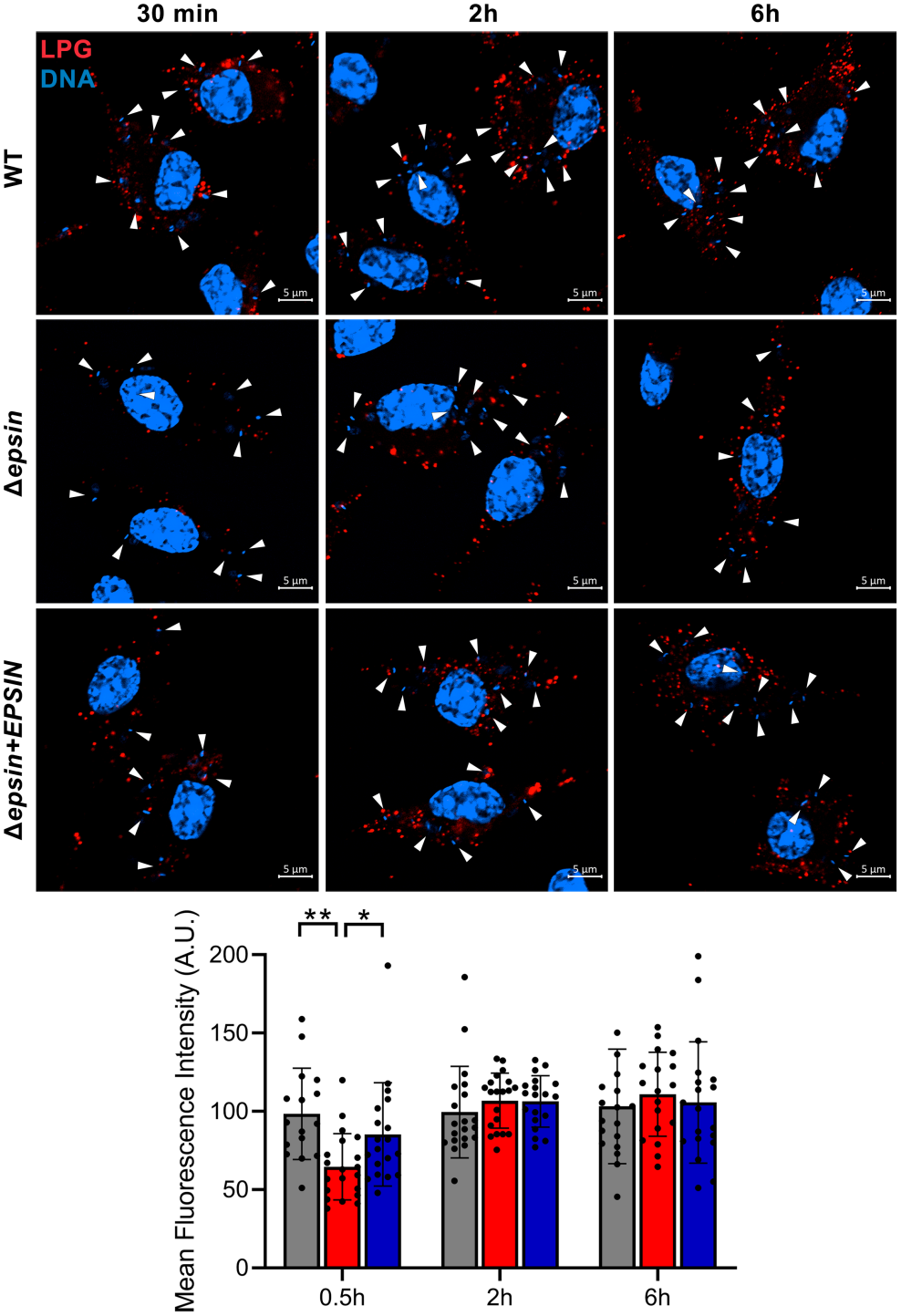
Epsin ablation delays LPG shedding in infected cells at very early timepoints. BMM were infected with metacyclic WT, Δ*Epsin* and Δ*Epsin*+*EPSIN* promastigotes and LPG distribution within infected cells was assessed by confocal immunofluorescence microscopy at 30min, 2h and 6h post-infection. DNA is in blue. White arrows denote internalized parasites. Representative images from 3 experiments are shown. Scale bar, 5µm. Graph represents comparison of mean fluorescence intensity between BMM infected with WT, Δ*Epsin* and Δ*Epsin*+*EPSIN* amastigotes at indicated time points. The data are presented as mean values ± SD from three independent experiments (n=20 infected cells per condition). **, P< 0.01; *, P< 0.05 according to two-way ANOVA multiple-comparison test.

As in the case of LPG, we also observed a decreased presence of GP63 on the surface of the parasites in Δ*Epsin* (Supp. Fig 1A). The protein levels of GP63 in the parasites do not vary between the different lines either. In brief, Epsin plays a role in the proper localization of both LPG and GP63 GPI-anchored factors on *Leishmania’s* cell surface.

## Discussion

The clathrin-mediated endocytosis (CME) pathway is found in all eukaryotic cells with various levels of homologies and differences (13,14,30,32,35). Epsin is an adaptor protein that plays many steps within this pathway (23,31–33) and its deletion in several pathogenic organisms impairs endocytosis, development, virulence and fitness (30–32,34–36). Here, we investigated the role of Epsin in the human parasite *Leishmania mexicana*. We first demonstrate that LmexEpsin shares a conserved ENTH domain compared to Epsin from other organisms. However, LmexEpsin did not contain any known binding domains, except for the two potential binding sites for clathrin and AP-2. We also show that LmexEpsin localizes to the flagellar pocket and contributes to optimal promastigote growth in axenic cultures and parasite survival in macrophages. Additionally, LmexEpsin colocalizes with LPG and assists to its localization and transfer into the host cell during early phagocytosis. Together, these findings identify LmexEpsin as a molecule that contributes to parasite growth and to proper organization of the promastigote surface and the host-parasite interface.

*Leishmania* promastigotes are covered by a thick glycocalyx composed predominantly of the virulence glycolipid lipophosphoglycan (LPG). LPG consists of a polymer of phosphoglycan repeat units attached to the parasite membrane through a glycosylphosphatidylinositol (GPI) anchor. Its complex structure implies an elaborate biosynthetic pathway, with at least 25 distinct enzymes predicted to be required for its synthesis, and that an equivalent number of proteins are involved in its intracellular trafficking and targeting to the parasite surface (45). LPG biosynthesis begins with the assembly of the GPI-anchor core on the cytocolic leaflet of the endoplasmic reticulum (ER) membrane. At a specific stage, the lipid-linked intermediate is translocated to the luminal leaflet, where anchor assembly continues (46). The GPI-anchored precursor is subsequently transported to the Golgi apparatus, where phosphoglycan repeat units are synthesised and incorporated into the elongating LPG molecule (46–48). Lastly, full-length LPG is then delivered to the parasite surface via the flagellar pocket and distributed across the cell body and flagellum (46,49,50). Despite substantial progress in elucidating LPG biosynthesis pathway, the molecaular mechanisms governing its delivery and distribution across the promastigote surface remain poorly understood. Here, we show that LmexEpsin is implicated in the optimal localization and expression of LPG on the parasite surface. In eukaryotic and yeast cells, Epsin-R was shown to be involved in the cellular secretory pathway at the level of the trans Golgi network (26,51,52), suggesting that LmexEpsin may be involved in LPG delivery to the surface on this axis. However, it must be noted that no Golgi protein binding domains and no homology, aside the ENTH domain, were found in LmexEpsin, implicating that this protein may be more involved at the plasma membrane. Furthermore, we identified potential clathrin and AP-2 binding domains, the latter of which reinforces the implication that LmexEpsin is found at the membrane (53). We also observe that LPG still localizes and distributes across the plasma membrane in Δ*Epsin* in fixed and permeabilized conditions, suggesting that LmexEpsin operates in an undescribed mechanism that ensures the proper surface expression of LPG. A better understanding of Epsin’s role in this delivery mechanism will enable us to better understand *Leishmania* biology, necessary for the development of novel therapeutic approaches.

LPG plays a central role in the life cycle of the parasite, contributing to the colonization of both the sand fly vector and mammalian host (3,4,6,54–56). Our interest to study this molecule stems from our intial observations of *L. mexicana* Δ*Epsin* promastigotes displaying a reduced parasite burden in infected macrophages and reports which demonstrate that *EPSIN* deletion in *T. brucei* affected the GPI-anchored VSG protein turnover, resulting in reduced viability. Considering that LPG is important for the parasite’s establishment within the phagolysosomal compartment of the infected cell, it would suggest that its impaired surface localization may lead to the observed parasite burden at earlier hours of infection; however, specifically for *L. mexicana*, it was shown that LPG defiency had little impact on parasite burden, replication and vacuole biogenesis in infected macrophages (57), suggesting that LPG mislocalization alone cannot account for the observed phenotype. This lead us to study GP63, another GPI-anchored protein abundantly expressed on the parasite surface (58). Previously, it was shown that GP63 deficient parasites were less virulent both *in vitro* and *in vivo* (59,60). Altough we did not observe any differences on the level expression of GP63, its improper localization to the surface could account for the reduced Δ*Epsin* parasite burden in infected cells. Whether these virulence factor surface mislocalization are involved in reduced parasite burdens in infected cells merit further investigations.

Considering that *Leishmania* depends on nutrient scavenging from infected host cells and that not all *Leishmania* secreted protein are aptly described (11,12,61), we also examined the possibility of whether LmexEpsin could be a parasite secreted factor. Interestingly, mammalian Epsin has been previously shown to interact with late endosomal soluble N-ethylmaleimide-sensitive factor attachment protein receptors (SNAREs) (62–66) and *Leishmania* Epsin is also reposrted capable of binding SNAREs (67). Moreover, *Leishmania* is known to recruit various SNAREs to the PVs (68,69) and use host-cell trafficking machinery to deliver virulence factors to specific cellular compartments (44,70). This suggests a potential role for LmexEpsin to interact with host SNAREs on various vesicular compartments, contributing to the fusion of these compartments to the PV and nutrient acquisition. Therefore, we generated LmexEpsin mNeonGreen-3XMyc expressing *L. mexicana* parassites and examined the LmeEpsin localization during infection. It concentrated in the flagellar pocket of both in promastigotes and amastigotes, where all endocytic and exocytic events were described to occur in trypanosomatids (50,71–73), was not detected outside the amastigotes, suggesting that LmexEpsin may be involved in intracellular parasitic mechanisms. Additionaly, Epsin was never described having a role outside of a cell for any organism (23,74), further indicating that nutrient scavenging outside the PV lumen is governed by other mechanisms that do not rely on Epsin. Epsin deficiency; however, may expalain the reduction of promastigote and amastigote growth observed in axenic cultures and in infected host cells, since Epsin deletion in other pathogenic organsims also resulted in affected growth and endocytic function (Rollen, Gaber, Manna. Although this observation may explain the observed phenotype for Δ*Epsin* parasites, it cannot explain the similar growth phenotype observed in Δ*Epsin*+*EPSIN*, despite restoring LPG localization to the surface. It was previously shown; however, that Epsin overexpression negatively impacted the maintenance of specialized cellular compartment in *Giardia lamblia* (32), optimal functioning of endocytic machinery (20,21,27) and cell division (38,75) in other eukaryotic cells. Moreover, overexpression of another endocytic protein in *Leishamania* had an adverse impact on parasite growth as well (76). Considering these observations and the poor understanding of *EPSIN* regulating mechanisms, it is reasonable to hypothesize that Δ*Epsin*+*EPSIN* parasites were unable to fully restore the WT phenotype due to LmexEpsin overexpression. Regardless, further studies are necessary to further uncover *Leishmania* endocytic mechanisms.

In summary, we demonstrate that *Leishmania* Epsin contributes to the parasite membrane bound virulence factor localization and impacts parasite health in its absence. Future studies will be required to further elucidate the mechanism responsible for the delivery of GPI-anchored proteins to the cell surface as well as unveil the mechanisms involved in the endocytic traficking. All this knowledge will further deepen our understanding of the parasites biology that may potentially identify novel targets or therapeutic approaches against the parasite.

## Materials and Methods

### Ethics Statement

All animal handling was performed in accordance with the protocols 2112–01 and 2110–04, which were approved by the *Comité Institutionel de Protection des Animaux* of the INRS-Institut Armand-Frappier. These protocols respect procedures on animal practice as instructed by the Canadian Council on Animal Care which are described in the Guide to the Care and Use of Experimental Animals.

### Comparative genomics

Sequences for relevant Epsin proteins were retrieved from UniProt (https://www.uniprot.org/) for *Homo sapiens* and from TryTrip (https://tritrypdb.org/tritrypdb/app) for *Trypanosoma brucei* (31), *Leishmania major* and *Leishmania mexicana*. Multiple sequence alignment was performed by using the UniProt alignment tool which uses the Clustal Omega algorithm. Retrieved sequences were passed through NCBI BLASTp to determine sequence homology and passed through Illustrator for Biological Sequences (IBS) V2.0 and Eukaryotic Linear Motif (ELM) resource to identify conserved domains and motifs and create ribbon representations. Images of sequence alignments that were taken from UniProt and ribbon representations that were created in IBS were subsequently mounted into a figure *via* Adobe Photoshop 2019.

### Antibodies

The mouse anti-phosphoglycan (Galβ1,4Manα1-PO_4_) CA7AE monoclonal antibody (IgM) was obtained from Cedarlane. The mouse anti-GP63 monoclonal antibody #96 (IgG2a) was kindly provided by Dr. W. Robert McMaster (University of British Columbia). The rat LAMP-1 monoclonal antibody 1D4B (IgG2a) was developed by J.T. August and purchased through the Developmental Studies Hybridoma Bank at the University of lowa and the National Institute of Child Health and Human Development. The mouse antibody Alba was obtained from the laboratory of Philippe Bastin (Trypanosome Cell Biology Unit, Institut Pasteur, Paris). The secondary antibody Alexa Fluor 568 goat anti-mouse IgM (µ Chain), Alexa Fluor 488 goat anti-mouse IgG2a (γ2a) and Alexa Fluor 568 goat anti-Rat IgG used for confocal immunofluorescence microscopy were obtained from Invitrogen-molecular probes. The secondary HRP-conjugated antibodies anti-mouse and anti-rabbit were obtained from Sigma Aldrich.

### Plasmids and Constructs

pBluescript II SK-*Epsin::*Δ*HYG* and pBluescript II SK-*Epsin::*Δ*BLAST* were generated the following way: First, the *EPSIN* gene was amplified by PCR from the genome of *L. mexicana* (MNYC/BZ/62/M379) parasites flanked from both sides by the *ClaI* restriction enzyme sites by using specific oligonucleotides (Forward primer: CGATTCATCGATATGAACTTTACACAGCAG and Reverse primer: CCTAGAATCGATTCACTTATGCTGCTGGTT) based on the predicted Epsin gene sequence ( LmxM.25.0670, TriTrypDB database). The PCR product was digested with *ClaI* and ligated into pBluescript II SK(-) vector (Addgene), generating pBluescript II SK-*Epsin*. The resulting construct was sequenced for confirmation of *EPSIN* gene presence. The fragments containing the *HYG* and *BLAST* resistance cassettes were excised with *NotI/EcoRV* from pLeish-Hygromycin and pLeish-Blasticidin respectively, blunted and inserted in the middle of the Epsin gene cut with *PmlI*, generating pBluescript II SK-*Epsin::*Δ*HYG* and pBluescript II SK-*Epsin::*Δ*BLAST*. To generate pLeish-Neomycin-*EPSIN* plasmid, the gene was excised with *ClaI* from pBluescript II SK-*EPSIN* and inserted into the *ClaI* site in pLeish-Neomycin.

### Parasite axenic cultures

Promastigotes of *L. mexicana* (MNYC/BZ/62/M379) and *L. major* NIHS clone A2 (MHOM/SN/74/Seidman) were cultured in *Leishmania* medium (M199-1X (Sigma) with 10% v/v heat-inactivated fetal bovine serum (Wiscent), 100 μM hypoxanthine (Bioshop), 10 mM HEPES (Bioshop) at pH 7.4, 5 μM hemin (Sigma), 3 μM biopterin (Sigma), 1 μM biotin (Sigma), and Penicillin (100U/ml) and Streptomycin (100µg/ml) (Gibco)) in an incubator at 26°C. *L. mexicana* Δ*Epsin* and *L. mexicana* Δ*Epsin+EPSIN* were cultured in *Leishmania* medium supplemented with 35µg/ml of Hygromycin B and 10 µg/ml of Blasticidin S or 35µg/ml of Hygromycin B, 10 µg/ml of Blasticidin S and 30µg/ml of Geneticin (G418, Life Technologies) respectively. The *Leishmania* lines used in this study were kept in culture for a maximum of 6 passages and periodically passaged in mice to maintain virulence.

### *EPSIN* gene targeting by homologous recombination and *EPSIN* tagging with Crispr/Cas9-T7 System

For the generation of *L. mexicana* M379 Δ*Epsin*, log-phase *L. mexicana* M379 promastigotes were electroporated in two steps with the *Epsin::*Δ*HYG* targeting construct (excised as a ∼4.5kB fragment from pBluescript II SK-*Epsin::*Δ*HYG*) and the *Epsin::*Δ*BLAST* targeting construct (excised as a ∼3.8kB fragment from pBluescript II SK-*Epsin::ΔBLAST*). First, promastigotes were electroporated in 0.2 cm Cuvettes in a Gene Pulser II (BIO-RAD) at 0.45 kV and 500 µF of high capacitance, as previously described in similar protocols (77,78), with 10µg of *Epsin::*Δ*HYG* construct. The parasites were grown in drug-free *Leishmania* medium for 24h and grown in selective medium containing 35µg/ml of Hygromycin B (Roche). The obtained *L. mexicana* M379 *Epsin/Epsin::*Δ*HYG* parasites were electroporated a second time with 10µg of *Epsin::*Δ*BLAST* construct to disrupt the second allele. The parasites were selected with both 35µg/ml of Hygromycin B and 10µg/ml of Blasticidin S (Life Technologies) after a 24h drug free growth period, generating the double-resistant *L. mexicana* M379 Δ*Epsin* parasites. For the generation of *L. mexicana* Δ*Epsin+*EPSIN parasites, *L. mexicana* Δ*Epsin* were electroporated with 10µg pLeish-*NEO-EPSIN* plasmid. The parasites were selected with 35µg/ml of Hygromycin B, 10µg/ml of Blasticidin S and 30µg/ml of Geneticin to obtain the triple resistant *L. mexicana* Δ*Epsin+EPSIN* parasites. The absence or presence of the *EPSIN* gene in the resulting resistant promastigotes was verified by PCR of genomic DNA and RNA.

To generate *L. mexicana* mNeonGreen-3XMyc, the CRISPR/Cas9-T7 system was used to tag Epsin as described in previous works and protocols (42). All relevant plasmids and constructs were kindly provided by Dr. Eva Gluenz (Institute of Cell Biology-Universität Bern) and all primers required for PCR amplifications were designed with leishGEdit online resource for CRISPR Cas9 genome editing in kinetoplastids. Very briefly, *L. mexicana* M379 parasites were first electroporated with pTB007 plasmid containing the Cas9 and T7RNA polymerase and were selected for with 35µg/ml of Hygromycin B. The resulting *L. mexicana* M379 Cas9-T7RNAP parasites were electroporated with PCR products for guide sgRNA (Target-specific sgRNA primer: GAAATTAATACGACTCACTATAGGAGCGCCACGTATACATATATGTTTTAGAGCTAGAAA and sgRNA scaffold primer: AAAAGCACCGACTCGGTGCCACTTTTTCAAGTTGATAACGGACTAGCCTTATTTTAACTTGCTATTTCTAGCTCTAAAAC) and C-terminal mNeonGreen-3XMyc tag derived from pPLOTv1 blast-mNeonGreen-blast plasmid (Forward Primer: TTGCAGCAGTTCTCCAACCAGCAGCATAAGGGTTCTGGTAGTGGTTCCGG and Reverse Primer: GTGGACAACATGCAGCAAGACCTCATCGTCCCAATTTGAGACACCTGTGC). The parasites were grown in selection medium containing 10µg/ml of Blasticidin S to obtain *L. mexicana* mNeonGreen-3XMyc. Presence of the tag was confirmed by confocal microscopy and western blot.

### Mammalian cell cultures

Bone marrow derived macrophages (BMM) were differentiated from the bone marrow of 7- to 12-week old 129B6 mice as previously described (79). The BMM were differentiated in Dulbecco’s modified eagle medium (DMEM, Gibco) with L-glutamin containing 10% v/v heat-inactivated fetal bovine serum (Wiscent), 10 mM HEPES (Bioshop) at pH 7.4, penicillin-streptomycin (Life Technologies) and supplemented with 15% v/v L929 conditioned medium (LCM) as a source for macrophage colony stimulating factor (M-CSF). To render the cells quiescent prior to parasite infection, the BMM were collected and seeded at 330 000 cells/well onto coverslips located at the bottom of 24-well cell culture plate for 24h in DMEM without LCM. The cells were always grown and kept in a humidified 37°C incubator with 5% CO_2_.

### *In-vitro* infections

Infections were done by using metacyclic promastigotes isolated from late stationary phase promastigote cultures by means of density gradient centrifugation as previously described (80,81). Briefly, the gradient was composed of 3 layers consisting of 1 ml of 25% w/v of Ficoll PM400 (GE Healthcare), 4ml of 10% Ficoll in M199 1x and with 4ml of DMEM medium lacking Fetal bovine serum containing late stationary phase promastigotes. The gradients were spun at 1400RPM for 10 min and the metacyclic parasites were isolated from the resulting interphase at the top of the 10% Ficoll layer. The parasites were opsonized in a solution containing 10% v/v of C57BL/6 serum in Hank’s balanced salt solution (HBSS, Gibco) for 30 min at 37°C, washed 3 times in HBSS and resuspended in cold DMEM prior to macrophage internalization. The BMM were then incubated with metacyclic promastigotes at 37°C and after 2h of incubation, the BMM were washed in HBSS 3 times to remove non-internalized parasites. The infected macrophages were then incubated until respective timepoints.

### Secreted Acid Phosphatase activity assay

Total acid phosphatase activity present in the supernatant of parasite cultures was determined by mixing 50 µl of parasite culture supernatant with 50µl of 100mM Sodium Acetate (pH 5.0) containing 1.6mg/ml of *p*-Nitrophenyl phosphate (Sigma). Samples were then incubated 30min at 26°C and the reaction was stopped by adding 10µl of 2N NaOH. The optical density was determined at 405 nm.

### Cell lysis and western blot analysis

*Leishmania* cells were collected into a 1.5ml Eppendorf tube and washed twice in ice cold HBSS. The parasites were then lysed on ice in 100µl of lysis buffer containing 1% NP40, 50mM Tris-HCL pH 8.0, 150mM NaCl, 1mM EDTA pH8.0, 50mM NaF, 10mM Na_4_P_2_O_7_, 1mM Na_3_VO_4_, 1.5mM EGTA, 10mM 1,10-phenanthroline and a c0mplete protease inhibitor cocktail (Roche) and the resulting lysates were stored at −80°C. Prior to use, the lysates were spun in a centrifuge at 4°C, max speed for 15 minutes to remove insoluble material. The lysates were then quantified by using the Pierce BCA Protein Assay Kit (Thermo Fisher) according to the manufacturer’s protocol. Following quantification, solutions containing 5µg of protein in Laemmli buffer were boiled at 100°C for 5 min, loaded onto SDS-PAGE gel and migrated. The proteins were then transferred onto 0.2µm PVDF blotting membranes (Amersham Hybond). The membranes were blocked in TBS1x-Tween20 0.1% solution containing 5% of Bovine Serum Albumin (BSA, Bioshop) for 1h, incubated with appropriate primary antibodies (Diluted in TBS1x-Tween20 0.1% solution containing 5% of Bovine Serum Albumin and sodium azide) overnight at 4°C and then incubated with the appropriate HRP-conjugated secondary antibody for 1h at room temperature. Membranes were incubated in ECL (GE healthcare) prior to visualization by Azure Biosystems Sapphire Biomolecular Imager and the data was analyzed by Sapphire capture software.

### Confocal immunofluorescence microscopy

For BMM, cells were seeded onto microscope coverslips located at the bottom of a 24-well plate and were infected with *L. mexicana* WT, *ΔEpsin*, *ΔEpsin*+EPSIN or mNeonGreen-3XMyc metacyclic promastigotes and incubated for the indicated timepoints. At respective timepoints, the infected BMM were washed with CBS1x (cytoskeletal buffer with Sucrose) two times and fixed in 3.8% PFA for 30 minutes, followed by a wash with PBS1x 3 times. The fixed cells were incubated in 50mM NH_4_Cl solution for 10 minutes, washed twice in PBS1x and then permeabilized with 0.5% Triton in PBS1x for 5 minutes and washed 3 times in PBS1x. The samples were then blocked in PBS1x containing 5% FBS for 1h, followed by another 1h incubation with primary antibodies. The samples were washed 4 times with PBS1x and then incubated with the appropriate secondary antibody for 1h. Macrophage and parasite nuclei were stained with Hoechst (Invitrogen). The samples were washed 5 times in PBS1X and the coverslips were mounted with FluorSave reagent (Sigma) onto glass slides before being visualized with a confocal microscope.

For parasites, sample preparation for confocal microscopy was done similarly as for infected BMM with a few modifications. Briefly, parasites were washed twice in PBS1x and plated in 24-well plates with coverslips at the bottom of the wells. The parasites were fixed in 2% PFA for 20 minutes, washed trice with PBS1x and were either blocked in 5% FBS solution followed by surface staining or they were permeabilized in 0.05% Saponin for 5 minutes and then blocked in 5% FBS solution followed by staining as described above. Saponin was present at all steps of incubation.

Analyses of all the samples prepared for confocal microscopy were performed on a Zeiss LSM980 AiryScan2 microscope using Plan-Apochromat 63x/1.40na Oil DIC Objective (M27) and images were acquired and processed with ZEN blue version 3.12 software and subsequently mounted into figures *via* Adobe Photoshop 2019.

### Statistics and reproducibility

GraphPad Prism 8 software was used to generate the graphs and statistical analyses. All experiments were conducted three independent times, with specifics described in figure legends. The methods for statistical tests, exact value of *n*, and definition of error bars are indicated in the figure legends; *, *P* < 0.05; **, *P* < 0.01; ***, *P* < 0.001; ****, *P* < 0.0001. All immunoblots and images shown are representative of these independent experiments.

## Data Availability

All data and information requests should be directed to the lead contact, Professor Albert Descoteaux

## Supporting information

The article contains supplementary Figure S1 and Videos S1-6 as supporting information

## Acknowledgments

We thank Hashem Almousa for the kind gift of the Alba antibody originating from the laboratory of Philippe Bastin and J. Tremblay for assistance in immunofluorescence experiments. We thank Hamlet Acevedo Ospina for his technical help during this study.

## Author contributions

RT and AD conceived and designed the study, contributed to the data analysis, drafted, and revised the manuscript. RT performed the experiments. RT and AD wrote and revised the manuscript. All authors read and approved the final version of this manuscript. All authors contributed to the article and approved the submitted version.

## List of abbreviations

AP-2: Adaptor protein 2
BMM: Bonne marrow derived macrophage
CME: Clathrin-mediated endocytosis
ENTH: Epsin NH2-terminal homology
ER: Endoplasmic reticulum
GGA: Golgi-localized, γ-ear-containing, Arf-binding protein
GP63: Glycoprotein 63
GPI: Glycosylphosphatidylinositol
LPG: Lipoposphoglycan
PV: Parasitophorous vacuole
SNARE: Soluble N-ethylmaleimide-sensitive factor attachment protein receptor
VSG: Variant surface glycoprotein

