## Supplemental figure 1 for "The unusual role of adaptor protein Epsin in *Leishmania* virulence factor localization"


Running title: Role of Epsin in *Leishmania*

### List of Materials:

Supplemental Figure S1: GP63 distribution on the cell surface is negatively affected in Δ*Epsin* parasites.

Supplemental Video S1: *L. mexicana* M379 infected BMM 72h post-infection.

Supplemental Video S2: *L. mexicana* LmexEpsin mNeon-Green-3XMyc infected BMM 2h post-infection

Supplemental Video S3: *L. mexicana* LmexEpsin mNeon-Green-3XMyc infected BMM 24h post-infection

Supplemental Video S4: *L. mexicana* LmexEpsin mNeon-Green-3XMyc infected BMM 48h post-infection

Supplemental Video S5: *L. mexicana* LmexEpsin mNeon-Green-3XMyc infected BMM 72h post-infection

Supplemental Video S6: *L. mexicana* LmexEpsin mNeon-Green-3XMyc infected BMM 96h post-infection

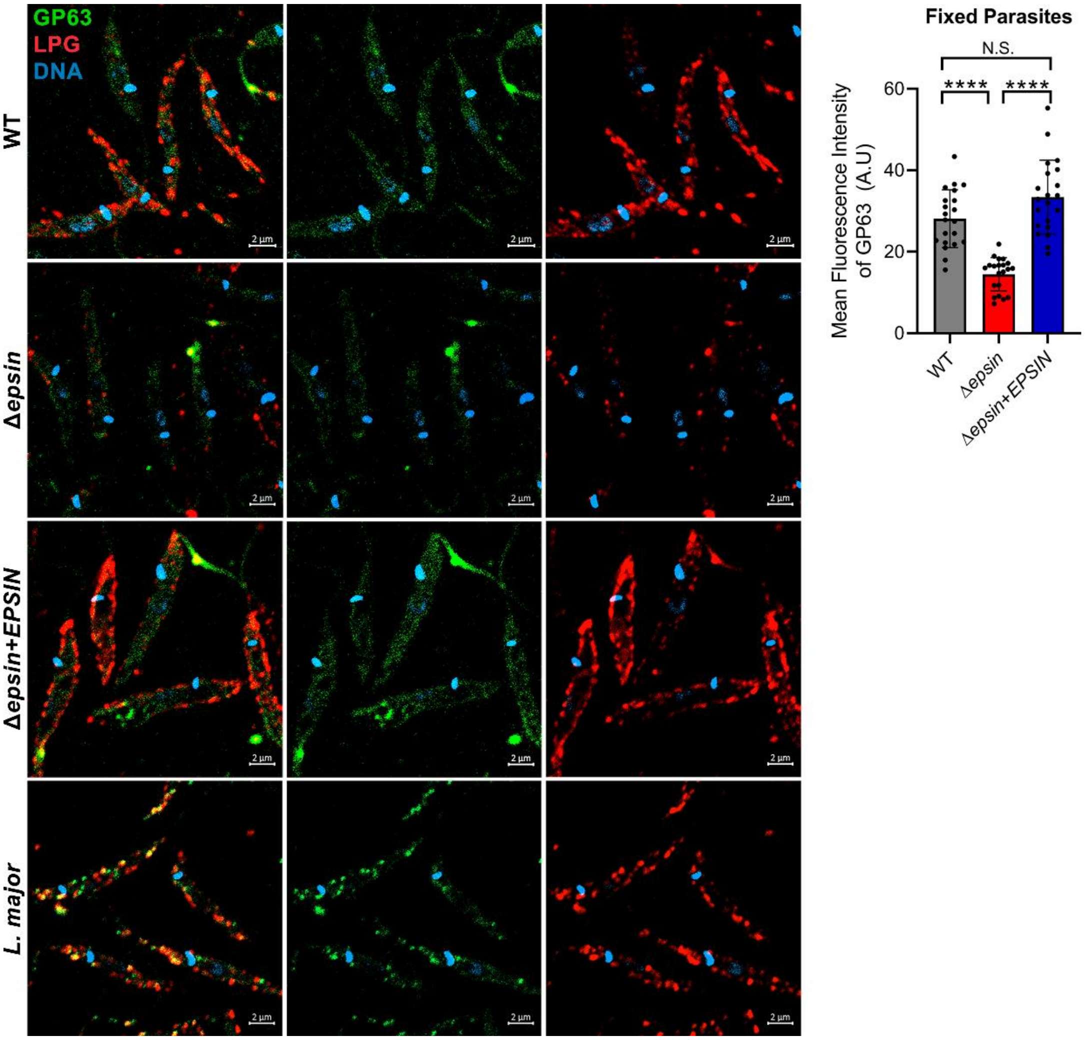


**Supplemental Figure 1: GP63 distribution on the cell surface is negatively affected in Δ*Epsin* parasites.**

Distribution of GP63 (green) in WT, Δ*Epsin* and Δ*Epsin+EPSIN* promastigotes assessed by confocal immunofluorescence microscopy. LPG distribution (red) was used as a control and DNA is in blue. *L. major* parasites were used as staining control. Representative images from 3 experiments are shown. Scale bar, 2µm. Graph represent comparison of mean fluorescence intensity between WT, Δ*Epsin* and Δ*Epsin+EPSIN*. The data are presented as mean values ± SD from three independent experiments (n=21 parasites per condition). ****, $P < 0.0001$ according to two-way ANOVA multiple-comparison test.
